# eGPS 2.0: A VOICE-powered platform for evolutionary and multi-omics analysis

**DOI:** 10.64898/2026.12.08.772407

**Authors:** Jianwei Zhang, Jianing Yang, Yichen Pan, Wanyu Zhang, Sumei Zhou, Haipeng Li, Dalang Yu

## Abstract

**Background:** Bioinformatics workflows for evolutionary biology and multi-omics studies are often fragmented across graphical applications, command-line tools, and ad hoc scripts. This fragmentation increases the learning burden, complicates reproducibility, and limits the accessibility of advanced analyses to users with different computational backgrounds.

**Methods:** We developed eGPS 2.0, a standalone multifunctional platform that combines a graphical user interface (GUI), command-line interface (CLI), and scripted execution interface (SEI) within a unified Java-based framework. The platform introduces VOICE (Versatile Open Input Click Execute), a module development model that standardizes data input, parameter management, and execution across heterogeneous modules. eGPS 2.0 also extends its functionality to the R and Python ecosystems through the companion packages R4eGPS and Py4eGPS.

**Results:** eGPS 2.0 currently provides more than 100 built-in modules spanning phylogenetic visualization, alignment browsing, gene-family exploration, heatmaps, Venn plots, sequence logos, gene-structure visualization, utility workbenches, and pathway-level analysis. The framework supports reusable parameter histories, key-value configuration files, plug-in development, and export of publication-ready graphics in both bitmap and vector formats. Together, these features provide a common infrastructure for existing and future plug-ins and external modules.

**Conclusions:** eGPS 2.0 provides a flexible and extensible environment for integrated evolutionary and multi-omics research. By bridging interactive, command-line, and script-based workflows, the platform lowers technical barriers while supporting reproducible analysis and modular software development. VOICE further offers a practical framework for scaling multifunctional bioinformatics software to diverse analytical scenarios.

## Introduction

Bioinformatics tools are indispensable for modern biological research^1^, yet end users interact with them through markedly different computational modes. The command-line interface (CLI) is efficient and scalable for batch processing and workflow automation. Graphical user interfaces (GUIs) lower the entry barrier by allowing users to work through menus, windows, and buttons rather than syntax-heavy commands. Scripted execution interfaces^2^ (SEIs), typically implemented in languages such as R or Python, provide flexibility for customized analyses, rapid prototyping, and reproducible workflows. Each mode has clear advantages, but most software emphasizes only one or two of them with cloud-based platforms^3^ and standalone desktop applications^4, 5^, leaving researchers to switch repeatedly between platforms during real projects.

This fragmentation is especially evident in evolutionary biology and omics analysis. Widely used packages such as MEGA^6^, PHYLIP^7^, DAMBE^8^, Arlequin^9^, DnaSP^10^, UGENE (www.ugene.net/), and Geneious(www.geneious.com/prime/) provide valuable functionality for sequence analysis, phylogeny, population genetics, and genome exploration. However, most were originally designed before the current era of large-scale, multi-omics datasets, and relatively few simultaneously support GUI-based exploration, command-line batch execution, and script-based reuse within a single extensible environment. As a result, researchers often combine multiple programs, manually transfer intermediate files, and reconfigure parameters repeatedly, which reduces efficiency and can complicate reproducibility.

In omics research, multifunctional analysis often relies on the R and Python ecosystems. These ecosystems are powerful and mature, but they also present trade-offs. R is particularly strong in statistical modeling and data visualization, whereas Python provides broader general-purpose programming flexibility and increasingly rich bioinformatics libraries. Nevertheless, both ecosystems still require programming literacy and usually provide limited support for deeply integrated desktop interaction. This can be a substantial obstacle for users who need both advanced computation and intuitive visual exploration.

Taken together, dedicated software suites lack flexible programmability and paradigm integration, while general-purpose scripting ecosystems demand steep programming expertise and offer limited GUI support. This dichotomy motivates the development of a unified platform that bridges these gaps. To address the limitations outlined above—namely, the paradigm rigidity of traditional software and the usability–programmability trade-offs of scripting ecosystems—we propose a novel software development paradigm: VOICE (Versatile Open Input Click Execute). VOICE is designed from the ground up to harmonize the three fundamental interaction modes in computational biology: CLI for efficiency and automation, GUI for accessibility and intuitive exploration, and SEI for flexibility and rapid prototyping. Rather than treating these modes as mutually exclusive alternatives, VOICE enables them to operate synergistically within a unified framework, allowing users to seamlessly switch between or combine modes according to their expertise and task requirements.

We previously released eGPS 1.0 in 2019^11^ as a comprehensive platform for evolutionary and genomic analysis. Over the following seven years, continued use by diverse researchers provided practical feedback on functionality, software architecture, and usability. Here we present eGPS 2.0, a multifunctional platform designed to bridge graphical, command-line, and scripted workflows for evolutionary and multi-omics analyses. The main contributions of this study include: a unified module development model integrating GUI, CLI and SEI not only for interactive users and module developers; R4eGPS and Py4eGPS extending the platform into broader computational ecosystems; 100+ modules for phylogenetics, visualization, and multi-omics analysis. Finally, pathway-level application examples are provided based on Wnt signaling.

## Results

### The novel unified architecture for diverse user groups and execution modes

The eGPS 2.0 framework serves five partially overlapping user groups: framework architects, module developers, command-line users, GUI users, and script-based analysts (Fig. 1A). To accommodate these groups, the platform retains three execution modes—GUI, CLI, and SEI—within a common software architecture (Fig. 1B). This design allows the same functional module to be accessed interactively, invoked from the command line, or integrated into scripted workflows, while remaining extensible for future development.

**Figure 1.**
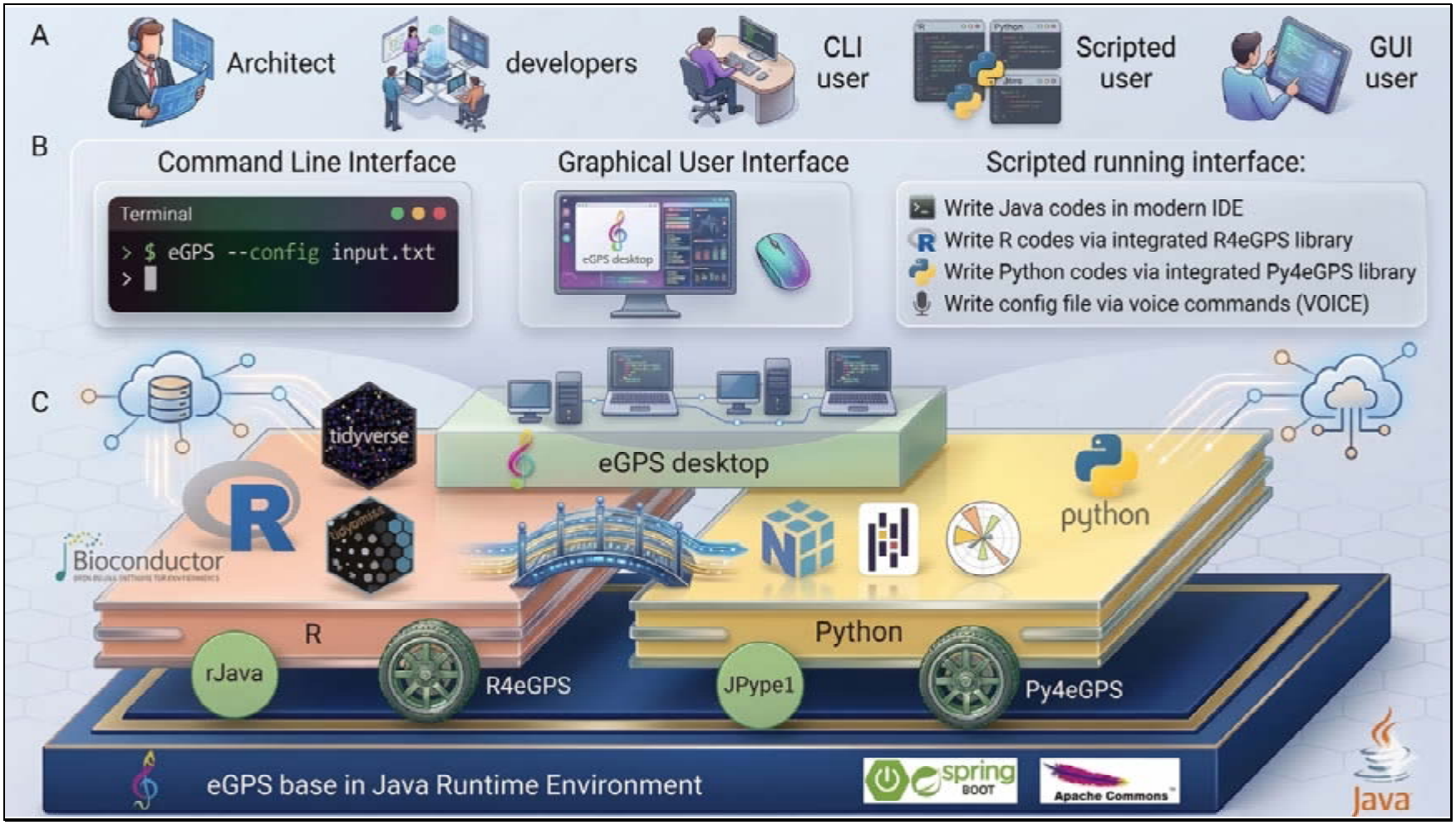
The architecture diagram of the framework of eGPS 2.1 that supports the three main user executing/running modes. (A) Five kinds of target eGPS users: (1) developers and maintainers of the main framework (architect); (2) module (built-in and plug-in) developers; (3) command-line users under terminals; (4) script-based bioinformatics analysts; (5) graphical interface users. (B) The three operational interfaces. The scripted running interface is supported by four approaches. IDE is the integrated development environment, like JetBrains IDEA, Eclipse. VOICE is the user and developers’ operation model to create and use modules framework. (C) The eGPS desktop not only includes the Java program but also contains the R package R4eGPS which serves as the bridge to connect the R and Java ecosystem. Users can invoke the eGPS functionalities in Command Line interface, Graphic user interface or the Scripted running interface. Both the Java and R developers and users are welcomed to contribute to the eGPS. Besides the Python package Py4eGPS also supported to invoke the core eGPS function with JPype1 with the same supports to the R language.

During the redesign from eGPS 1.x to 2.0, we simplified the underlying architecture, standardized the interface framework, and improved portability across major desktop operating systems. From version 2.1 development principle was fundamentally revised: instead of insisting on fully native implementations, we allowed the pipeline to incorporate wrapped mature third-party software when needed, thereby ensuring both functional completeness and end-to-end workflow execution. The software runs on Windows and macOS and can also be launched in Linux environments with X-server support. In addition to the desktop core, eGPS 2.0 includes R4eGPS and Py4eGPS, which expose the core functionality to R and Python users and extend the ecosystem beyond direct GUI use (Fig. 1C). To improve consistency across modules, commonly used interface parameters are managed through a global Preferences panel, including font and icon sizes. The main menu also now provides bug reporting, version history, and FAQ access, while the status bar includes shortcuts for recently opened modules and daily usage tips (Fig. 2).

**Figure 2.**
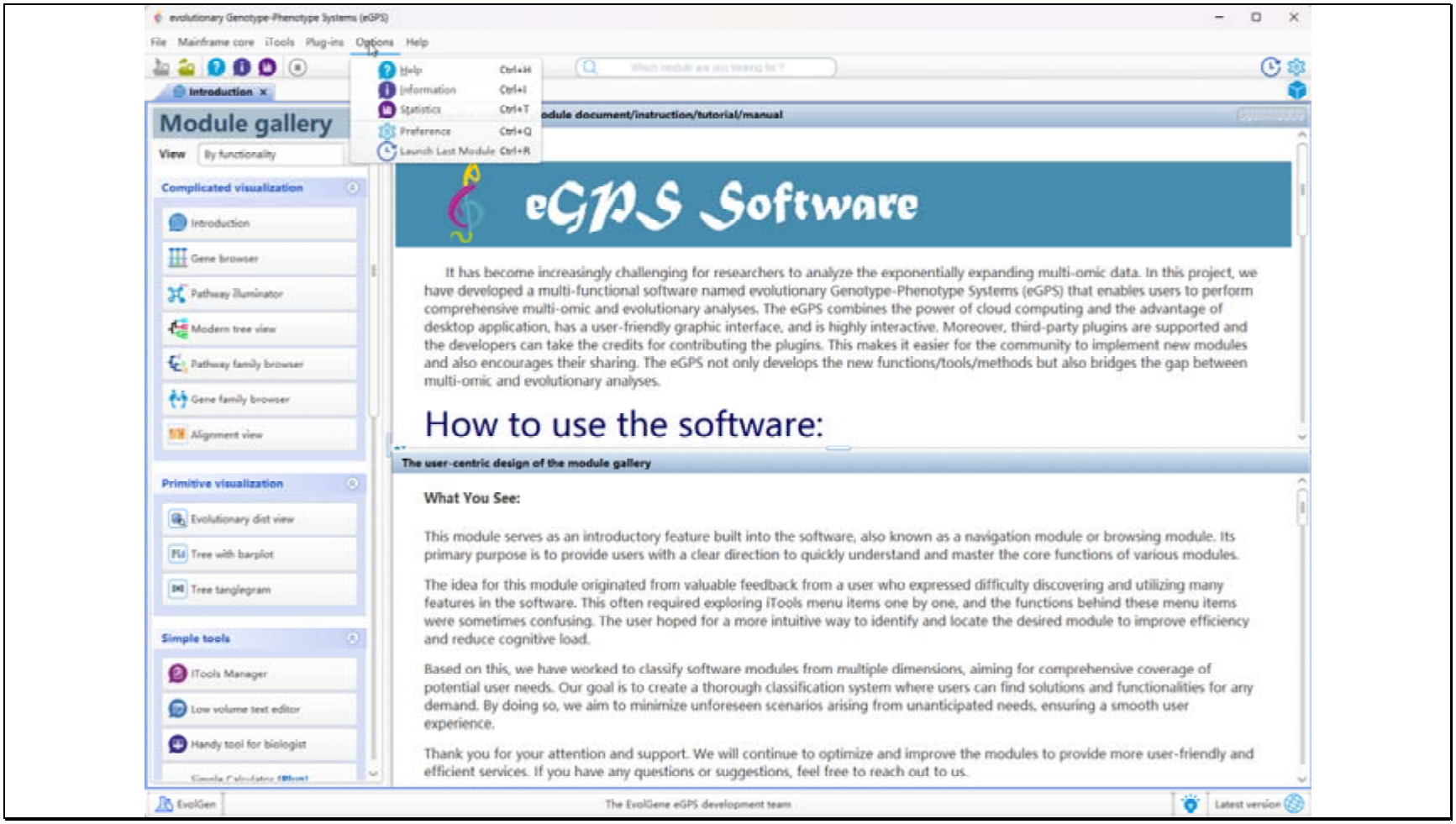
The aesthetically pleasing graphic interface of eGPS 2.0 The snapshot of the graphic interface of eGPS 2.0 that the first appearance module is the navigation module or module gallery on MS Windows. Areas from top to bottom is the menu, toolbar, module area (carries modules after various open module actions) and bottom status bar (including the module develop credits, tips one day and the last version of the software).

We implemented a modern and user-centered graphical interface. The graphical interface was comprehensively redesigned to improve clarity, aesthetics, and learnability (Fig. 2). Menu items were reorganized, toolbar buttons were simplified and enlarged, and the framework now supports richer prompt and feedback messages, including SVG vector icons (Fig. S1). Complex visualization modules adopt a common layout with a control panel on the left, a central display canvas, and a right-hand panel for direct adjustment of graphical elements (Fig. 3). This structure enables both global control and fine-grained interactive editing through mouse and keyboard events.

**Figure 3:**
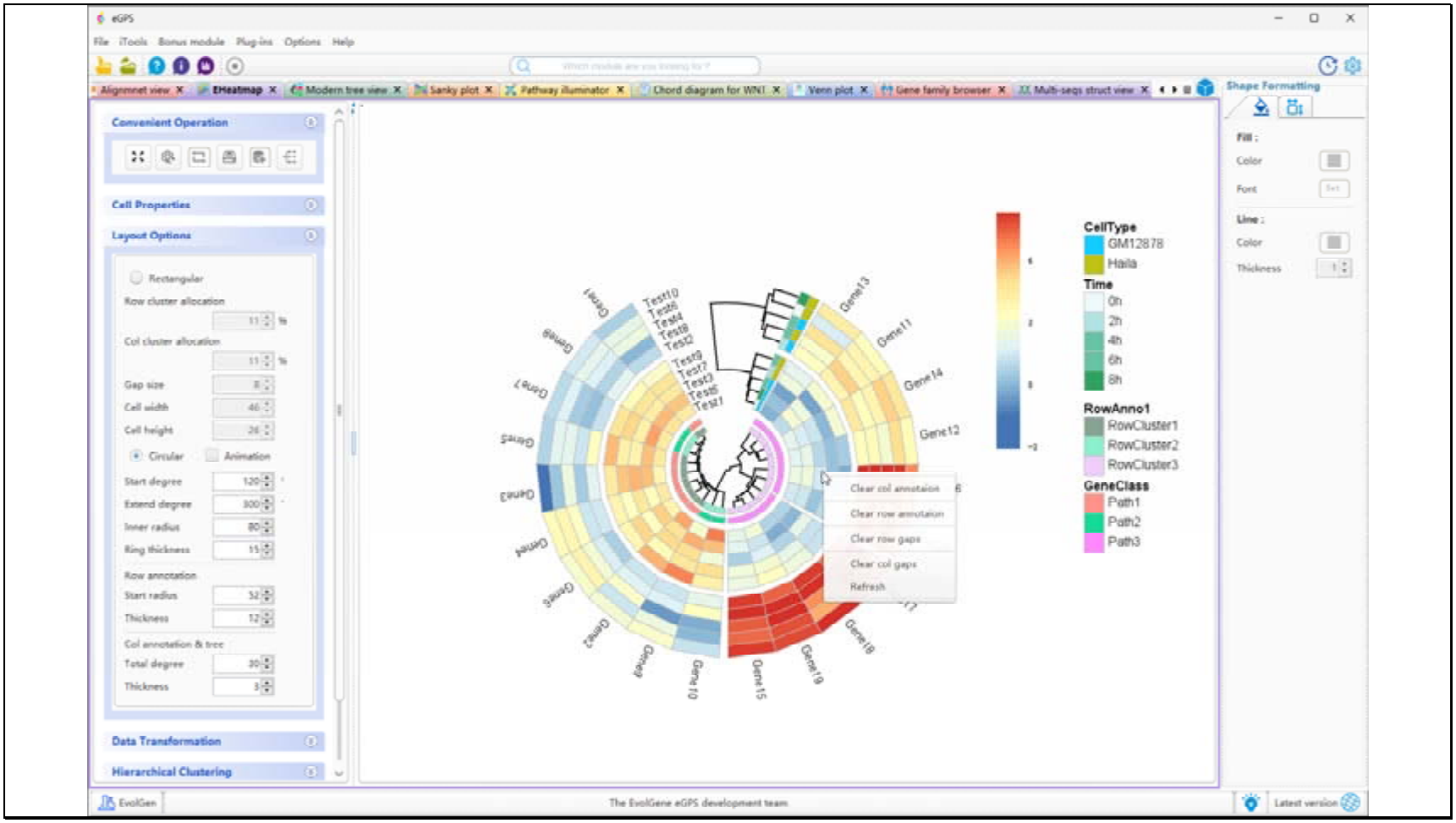
The represented complex graphic module design with control panel on the left, display panel in the center and adjustment panel on the right. In the middle, the interactive operations are supported by right click the mouse. Control panel normally features operations applied to the whole figure, while the right adjust panel usually function as precise graphic elements adjustment. See also Fig. S4 and Fig. S5 for more demos.

Several user-centered functions were added to shorten the learning curve. A first-use interactive tutorial (Fig. S2) introduces the main operating logic of the software. The default Module Gallery presents available graphical modules together with categorized descriptions and help documents, enabling users to quickly identify appropriate tools for specific analyses. A keyword-based Module Searcher (Fig. S3) provides fast access to target modules, and standardized toolbar buttons expose module-specific help, usage information, and feature statistics. Together, these components make the software easier to navigate for both new and experienced users.

### The VOICE model integrates GUI, CLI, and scripted workflows

One of the main challenges in multifunctional bioinformatics software is managing large numbers of runtime parameters while preserving usability and reproducibility. To address this issue, we developed VOICE (Versatile Open Input Click Execute), a general module development model based on a two-step logic: data input followed by program execution (Fig. 4A). VOICE provides a standardized interface for parameter collection and execution control, allowing developers to reuse a common input framework across computational and visualization modules (See Methods for details).

**Figure 4.**
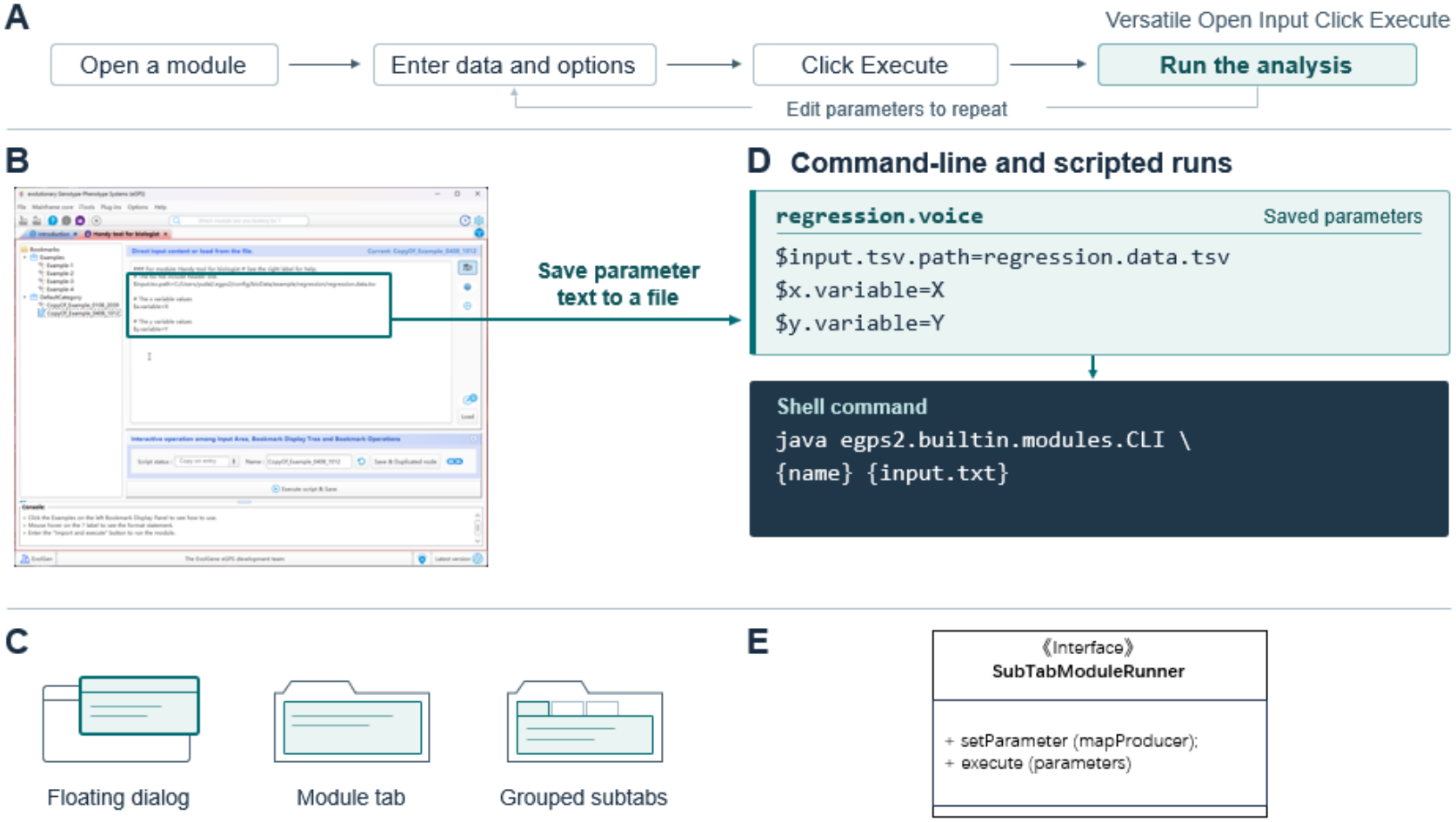
VOICE module developing model (A) The design principles of the VOICE module developing model. As a versatile software developing technique, the usage principle is intuitive as human “how to load the elephant to the refrigerator”. We first open the module, then input the parameters, next is click the running button, finally step is waiting the program to stop. (B) A snapshot of the implementation of VOICE with GUI in eGPS 2.0. Users can interactively edit the file, managing input data and parameters via the left-side bookmark panel. All parameters can be entered through text input or quickly inputted via the graphical interface. The components are as follows: top left is the bookmark management area; all records displayed as a tree. Users can create the bookmark through the Bookmark operation panel. Top right is the content input area; users can either input by editor or an external text file. The right-side button contains the convenient functionalities like wrap the text, toggle focus mode and give example. Bottom is the Console area making output reflections. (C) A carton illustration of the scenario applied by Command Line. Users can import the saved configuration file as command line parameters, thus conveniently integrating it into the bioinformatics analysis workflow and supporting reproducible runs. {name} module the module launch class that implement the SubTabModuleRunner interface path like egps2.module.fastadumper.Runner and {input.txt} is the content that input in the VOICE GUI. (D) Three VOICE GUI scenarios are commonly employed, see https://www.yuque.com/u21499046/egpsdoc/hxgq12vme7gkyuqg for real examples. The first is the appear as a separate dialog. Normally, the dialog will disappear when user click the running button. The second is directly embedding inside tab. The third one is organizing the VOICE panels into a container and grouping as subtab see Fig. 6 for snapshot. (E) The implemented workhorse codes are the subclass of the SubTabModuleRunner with Based on strict code specification and concise interface design.

In GUI mode, users can save analysis configurations as bookmarks and reuse them as templates for subsequent analyses, either with the original parameters or with minor modifications (Fig. 4B). For modules that support command-line execution, users can save the parameter text entered in the GUI directly as a key–value configuration file. They can then pass this file to the module from the command line or invoke the same module from a script for batch processing (Fig. 4C). The configuration file thus serves both as input to an automated workflow and as a record of the parameters needed to reproduce the analysis.

Developers can also extend eGPS by embedding VOICE input components in utility or visualization modules (Fig. 4D) or by using VOICE to wrap external tools. The module execution interface provides a basis for programmatic access (Fig. 4E), allowing developers to call eGPS functions from Java, R, and other environments through their respective language interfaces. The model therefore links the strengths of GUI convenience, CLI efficiency, and SEI flexibility within a shared operational framework. We adopted a properties-inspired syntax for VOICE as a pragmatic compromise between readability, simplicity, and maintainability. Dot-delimited keys provide lightweight hierarchical organization, key=value pairs remain intuitive for manual editing and reuse, and our extension with # comments improve inline documentation and collaborative maintenance.

### Integration with the R and Python ecosystems

To extend eGPS beyond standalone desktop use, we implemented R4eGPS and Py4eGPS (Fig. 5 A). R4eGPS uses rJava to invoke core computational and visualization functions from R scripts (Fig. S5), allowing users to combine the statistical capabilities of R with the interactive graphics and object-oriented framework of eGPS (Fig. 5A). Py4eGPS provides analogous functionality for Python through JPype1, making the Java-based core accessible from Python workflows. These bridges allow users either to launch eGPS graphical components from scripts or to access selected computation and visualization functions without opening the full desktop application (Fig. S6 and Fig S7). As a result, eGPS can participate in larger scripted workflows while retaining the advantages of its desktop interface.

**Figure 5.**
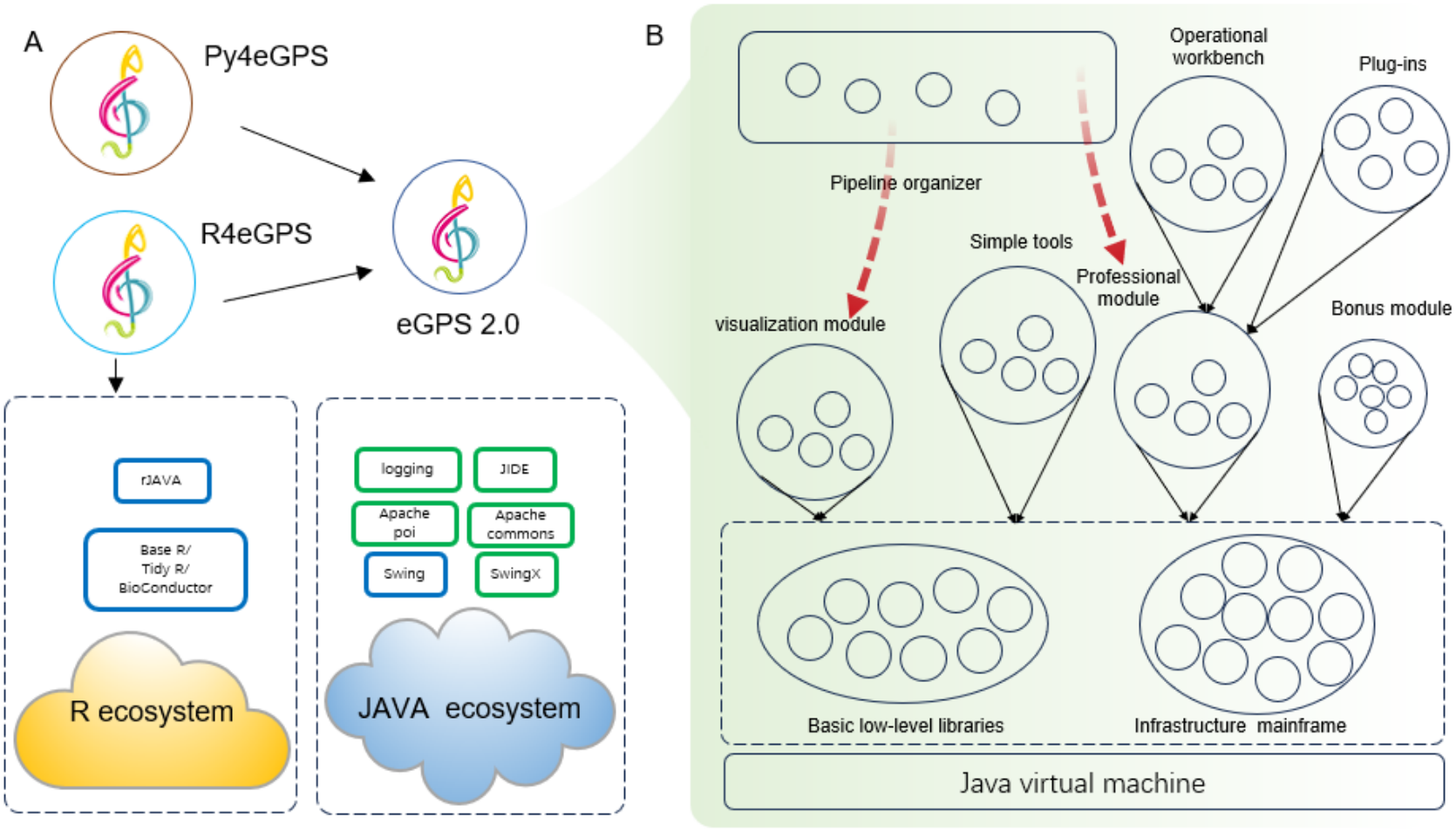
The schematic diagram of eGPS building technical routes (A) The eGPS 2.0 is stand on the main JAVA infrastructure library, the R4eGPS invokes functions of the eGPS through the rJava R package. By taking such technical route, the R and JAVA ecosystem could be combined to acerate the phylogenetic and multi-omics studies. The Py4eGPS Python package is built on the JPype1 library, so that the Python ecosystem can also be (B) The eGPS software is powered by the Java virtual machine. The modules of it can be categorized into several categories. The figure divided these modules into 9 parts by one criterion that same as the snapshot on the default in Fig 1. See https://github.com/EvolGenLab/eGPS_2.0 for the current modular scheme.

Take the “Modern Tree View” for example, when R and Python users want to interactively watch the phylogenetic tree, just directly invoke the open_modern_tree_view() function after correctly configuration. See the Readme of https://github.com/EvolGenLab/eGPS_2.0/tree/main/Py4eGPS and https://github.com/EvolGenLab/eGPS_2.0/tree/main/R4eGPS for details. In such way, user can obtain the interactive power of the eGPS instead of the static graph. R4eGPS and Py4eGPS expose selected eGPS 2.0 functions through rJava and JPype, respectively.

### A growing module ecosystem and support for plug-in development

eGPS 2.0 currently includes more than 100 built-in modules, spanning professional analysis tools, visualization modules, utility functions, and workflow-support components (Fig. 5B, see document for details). Internal development has proceeded through more than 500 iterations since the early 2.1 series, reflecting sustained refinement of the framework and modules. Core infrastructure modules such as a file resource manager (Fig. S8) and text editor (Fig. S9) have already been incorporated to support smoother end-to-end workflows.

Beyond built-in modules, non-GUI libraries exposed through the Java API allow developers to reuse core data structures and utilities, such as tree parsing and tree manipulation, in custom modules or plug-ins. Publication-ready output can be exported to multiple bitmap and vector formats, including JPG, PNG, PDF, SVG, and PPTX.

To further enhance extensibility and community contribution, eGPS 2.0 introduces a standardized plugin development framework anchored by two primary architectural patterns: the *IModuleLoader* interface and the *FastBaseTemplate* base class. This dual-path design accommodates diverse development complexities while ensuring seamless integration into the eGPS ecosystem.

For complex modules requiring explicit control over initialization, dependency management, or custom panel construction, developers can implement the *IModuleLoader* interface. This approach allows for a clear separation between the module’s logical loader and its graphical user interface components, providing maximum flexibility for advanced functionalities. Conversely, for rapid development of standard analytical or visualization tools, developers can extend the *FastBaseTemplate* class. This template encapsulates common interaction logic and UI scaffolding, enabling researchers to focus primarily on the core algorithmic implementation without managing boilerplate code.

### Representative modules from phylogenetics to multi-omics

The current module catalog can be organized by function, application field, module complexity, and dependency on the main framework (Fig. 2 and Fig 5B). To illustrate the breadth of the platform, we highlight representative modules for phylogenetic and multi-omics analyses.

For phylogenetic studies, eGPS provides interactive tools for alignment inspection, tree visualization, and gene-family exploration. The Alignment View module supports both continuous and interleaved layouts with color-rendered alignment display (Fig. S10) and site/sequence marking for rapid navigation. The Modern Tree View (Fig. S11) plug-in supports multiple tree layouts, interactive editing, and a creative mode that allows users to construct or adjust tree topologies manually when only an image rather than a Newick file is available. The Gene Family Browser further integrates phylogenetic context with gene-feature exploration.

For omics applications, eGPS includes an Eheatmap module for rectangular and circular heatmaps with rich annotations, a Venn Plot module supporting classical Venn diagrams, UpSet-style visualization, and plain-text set summaries, a Gene Browser for interactive exploration of gene structure and protein domains. The Sequence Logo module generates sequence logos from aligned DNA, RNA, or protein sequences, showing the nucleotide or amino acid composition and degree of conservation at each position (Fig. S12). Collectively, these modules allow users to move between data processing, visualization, and interpretation within one environment.

## Discussion

eGPS 2.0 was developed in response to a persistent problem in computational biology: researchers often need the convenience of a GUI, the efficiency of command-line execution, and the flexibility of scripting, yet few platforms combine all three in a coherent and extensible manner. Our goal was not merely to aggregate heterogeneous functions, but to build a common framework in which these execution modes can interact productively (Fig. 6).

**Figure 6:**
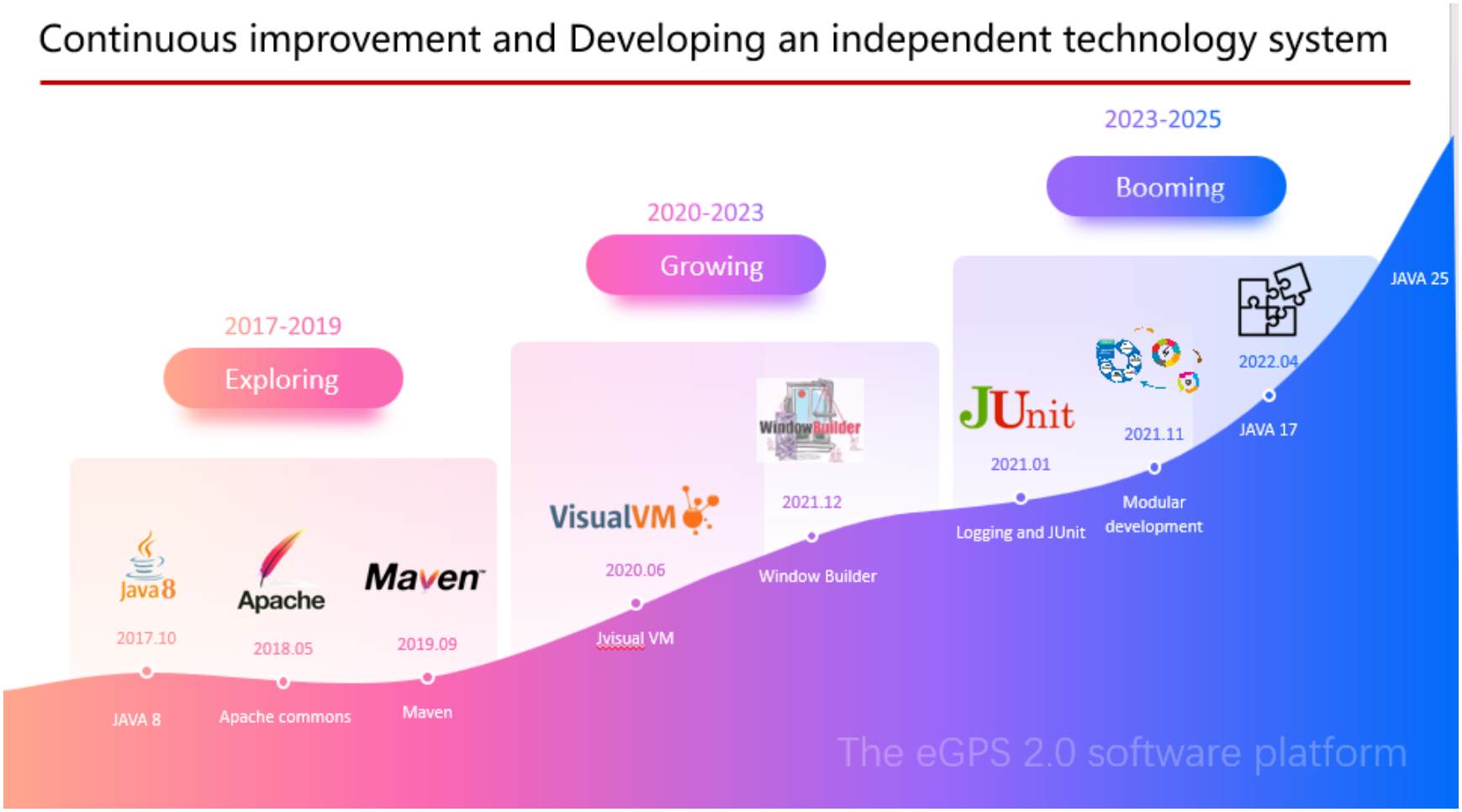
Continuous improvement and developing an independent technology system

The platform also reflects a practical balance between independent implementation and strategic reuse. Independently developing core functions gives greater control over algorithms, interfaces, and long-term maintainability, but building an entire multifunctional ecosystem from scratch is resource-intensive. Conversely, heavy reliance on third-party wrappers can accelerate feature growth but may increase technical debt and reduce transparency. In eGPS 2.0, we prioritize independent implementation for core functions while allowing controlled integration of external software when doing so clearly improves usability or coverage.

VOICE emerged from this long-term development process as a general solution to a recurring design challenge: how to keep module development scalable while making parameter-rich analyses accessible and reproducible. By unifying input, configuration, and execution logic, VOICE simplifies module design for developers and creates more consistent workflows for users. Its value is especially apparent in modules that need to support both interactive use and scripted re-execution.

Future work will focus on quantitative benchmarking against established tools, broader migration of legacy modules from the 1.x series, and continued expansion of the plug-in and open-source ecosystem. Even in its current form, eGPS 2.0 provides a practical environment for evolutionary and multi-omics analysis, particularly for users who require close interaction between visualization, computation, and workflow management.

## Materials and methods

### eGPS 2.0 core framework architecture

The eGPS 2.0 desktop core is implemented in Java 25 using the Swing library for graphical user interface components. The framework adopts a modular architecture in which all functional modules inherit from the eGPS-base and eGPS-shell with the VOICE paradigm (see VOICE Technical Implementation). This design ensures that every module, whether built-in or third-party, follows the same two-phase lifecycle: parameter collection followed by execution. External Java archive dependencies are distributed with the software, and the use of third-party libraries is documented in the user manual and module help pages.

### Implementation of the Module Gallery

The main framework includes an introductory navigation module, referred to as the Module Gallery, whose purpose is to help users quickly understand the scope and core functions of each module. Modules are classified by functionality, application field, complexity, and dependency on the main framework.

At the programming level, the top-level module interface *IModuleLoader* provides default methods for loading English and Chinese documentation (*getEnglishDocument()* and *getChineseDocument()*). By default, these methods render *manual_en.html* and *manual_zh.html*, respectively, although developers may override them when customized documentation is needed. The same documentation can also be accessed through the standardized help button on the toolbar.

### VOICE paradigm technical implementation

Briefly, the core techniques include the interactive GUI construction codes and properties file parsing engine. The GUI is repetitive iterated after hundreds of modifications and the parsing engine is process the input context line by line and then organized by the HashMap for key and values. The values will automatically annotate into correct type. Please see the online documents in https://github.com/EvolGenLab/eGPS_2.0 for the architecture, design and step by step tutorial.

### Plugin Development and Third-Party Integration

eGPS 2.0 provides a public Java API for building custom plugins. Any class implementing *IModuleSignature* is considered a module. Plugins are discovered at runtime via a service loader mechanism: developers implement *IModuleLoader*, package the compiled classes into a JAR with a service provider configuration file, and place the JAR into the plugin’s directory. The framework automatically loads the plugin on the next launch after validating against *eGPS2.plugin.properties*, which specifies the launch class and dependent JARs.

Two deployment modes are supported: built-in mode (modules shipped with the application) and plugin mode (external JARs). Both follow the same VOICE-compliant lifecycle. Please see the online documents in https://github.com/EvolGenLab/eGPS_2.0. After package the modules, plugins are packaged as independent JAR files containing a mandatory *eGPS2.plugin.properties* configuration file, which specifies the entry class (launchClass) and optional dependencies. The eGPS shell employs a robust discovery mechanism that scans both the internal classpath and the external *∼/.egps2/config/plugin/* directory. Discovered modules are managed through a configuration-backed loading system, allowing users to activate or deactivate specific plugins via the Module Gallery or management interface. Notably, the system handles namespace conflicts by prioritizing classpath-built modules over plugin duplicates, ensuring system stability. This structured yet flexible plugin architecture not only lowers the barrier for third-party developers but also facilitates the sustainable growth of the eGPS module ecosystem beyond the core development team.

### Implementation of the Module Gallery in GUI mode

The graphical user interface is built on the Swing library. The main framework includes an introductory navigation module, referred to as the Module Gallery, whose purpose is to help users quickly understand the scope and core functions of each module. Modules are classified by functionality, application field, complexity, and dependency on the main framework.

At the programming level, the top-level module interface *IModuleLoader* provides default methods for loading English and Chinese documentation (getEnglishDocument() and getChineseDocument()). By default, these methods render manual_en.html and manual_zh.html, respectively, although developers may override them when customized documentation is needed. The same documentation can also be accessed through the standardized help button on the toolbar.

### Command-line and scripted execution support

#### Command-line interface (CLI)

eGPS 2.0 exposes its core functionalities through a unified CLI launcher. The launcher supports two invocation modes: (1) configuration mode, which loads a parameter set previously saved from the GUI, and (2) direct argument mode (like running program in the Linux), where parameters are specified as command-line flags. Both modes invoke the same underlying execute () method that ensuring consistent behavior across interfaces. The CLI operates in headless mode, requiring no graphical environment, making it suitable for batch processing, high-performance computing clusters, and integration into existing pipelines.

#### Scripted execution interface (SEI)

For programmatic access, eGPS 2.0 provides a unified mechanism that allows scripts to invoke any VOICE-compliant module. The invoker accepts parameters as key-value pairs, validates them against the module’s parameter descriptor, and calls the execution core. This API is exposed through three language bindings:

(1) Java: Direct API access by including the eGPS jar file as libraries
(2) R (via R4eGPS): provides the corresponding functions
(3) Python (via Py4eGPS): provides the corresponding class and methods

All three bindings share the same underlying implementation, guaranteeing identical execution results regardless of the calling language.

### Integration with R and Python ecosystems

#### R integration (R4eGPS)

The R4eGPS package bridges eGPS 2.0 to the R ecosystem using rJava, which allows R sessions to spawn and communicate with a Java virtual machine (JVM). R4eGPS exposes two modes of operation: (1) GUI mode, which launches the full eGPS desktop interface from an R script, enabling interactive visualization within R workflows; and (2) headless mode, which invokes specific modules directly without opening the GUI window, returning results as R objects. The headless mode is implemented by calling the same ModuleInvoker API used by the CLI, with automatic type conversion between Java and R data types (e.g., Java String[] to R character vector, Java DataFrame to R data.frame).

#### Python integration (Py4eGPS)

The Py4eGPS package provides equivalent functionality for Python via JPype1, a library that bridges Python and Java runtimes. Py4eGPS follows the same dual-mode design: users can either launch the full GUI or invoke modules programmatically in headless mode. Type conversion is handled transparently (e.g., Python list to Java ArrayList, Python dict to Java HashMap). The package is designed to mirror the R4eGPS API as closely as possible, minimizing the learning curve for users working across both ecosystems.

Both bridges share a common architecture: they initialize a JVM instance (configurable via environment variables), load the eGPS core JAR files, and provide wrapper functions that serialize input parameters, call the Java class, and deserialize results. This design ensures that any module developed under the VOICE paradigm is automatically accessible from R and Python without additional wrapper code.

## Data availability

No primary datasets were generated or analyzed in this study.

## Code availability

eGPS is freely available at http://www.egps-software.net/. Source code repositories are hosted at https://github.com/yudalang3/, including representative components such as egps-base, egps-shell, and all extensions including modules and plug-ins. End-user releases of the bundled software are available from the eGPS_v2.0 releases page on GitHub.

Besides the Github, the documents are also hosted in Yuque, here list the documents: https://github.com/EvolGenLab/eGPS_2.0

https://www.yuque.com/u21499046/egpsdoc

https://www.yuque.com/u21499046/ egps2-english

## Acknowledgments

We thank the BeautyEye library for inspiration in modern GUI design.

- We thank the pheatmap R package for color-scheme ideas and test data.
- We thank the NCBI main website for inspiration in the graphic design of the module searcher.
- We thank Professor Ya-Ping Zhang and Lin Li for valuable advice and encouragement.

## Authors’ contributions

Conceptualization: Dalang Yu, Haipeng Li Experiment or coding: All of authors writing: All of authors supervision & funding acquisition: Dalang Yu, Haipeng Li

