## Supplementary material for "eGPS 2.0: A VOICE-powered platform for evolutionary and multi-omics analysis": Suplemental figures

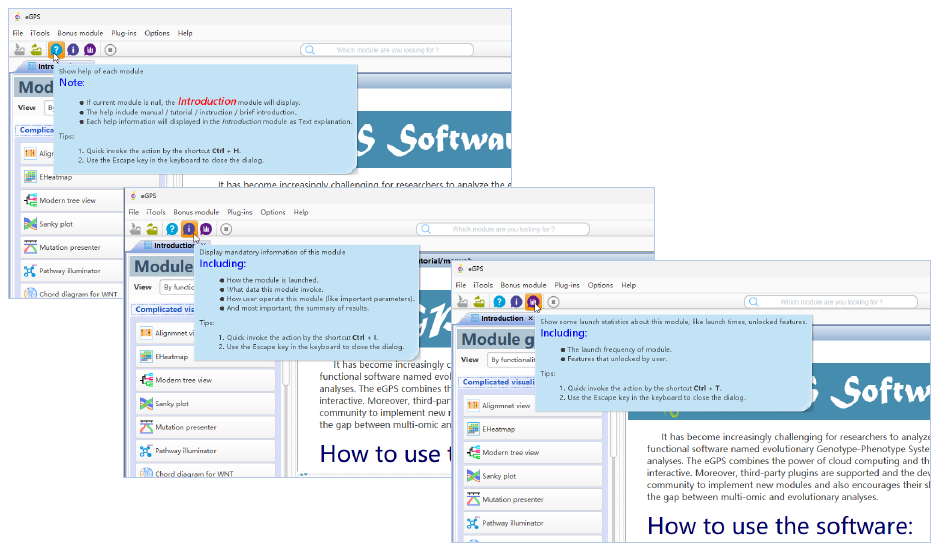

Fig. S1: A variety of prompt messages, take the button tooltips for example.

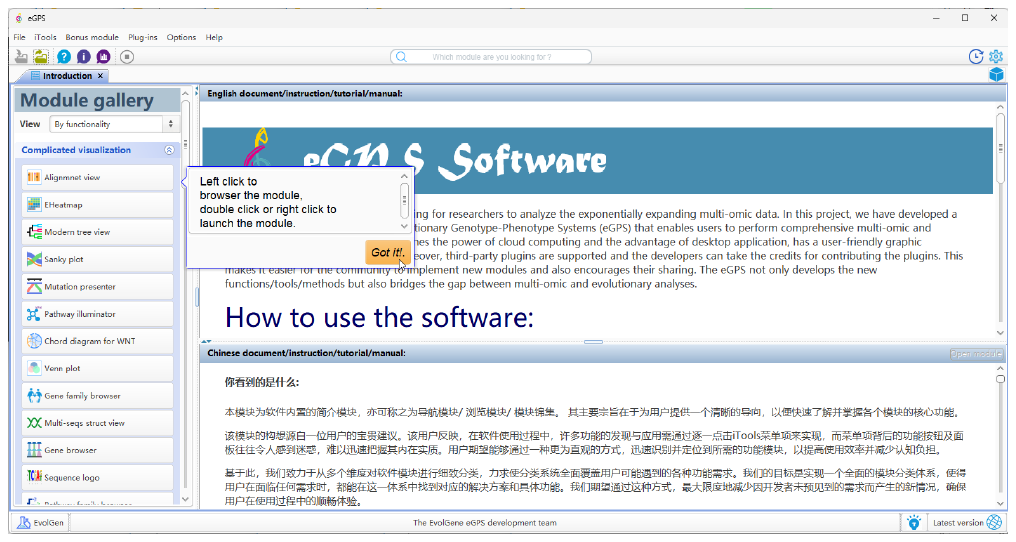

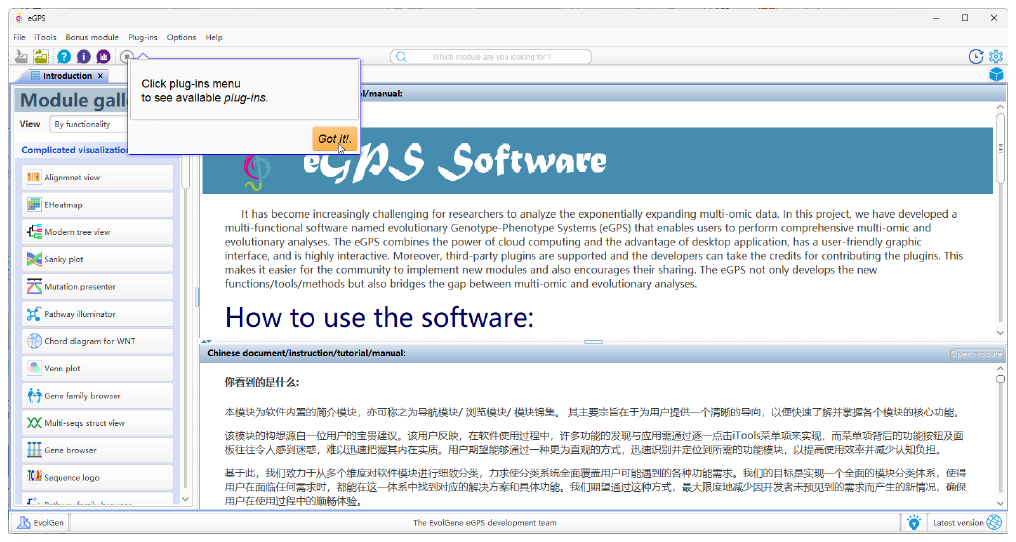

Fig. S2: First-time User Experience Interactive Tutorial (A up, B bottom)

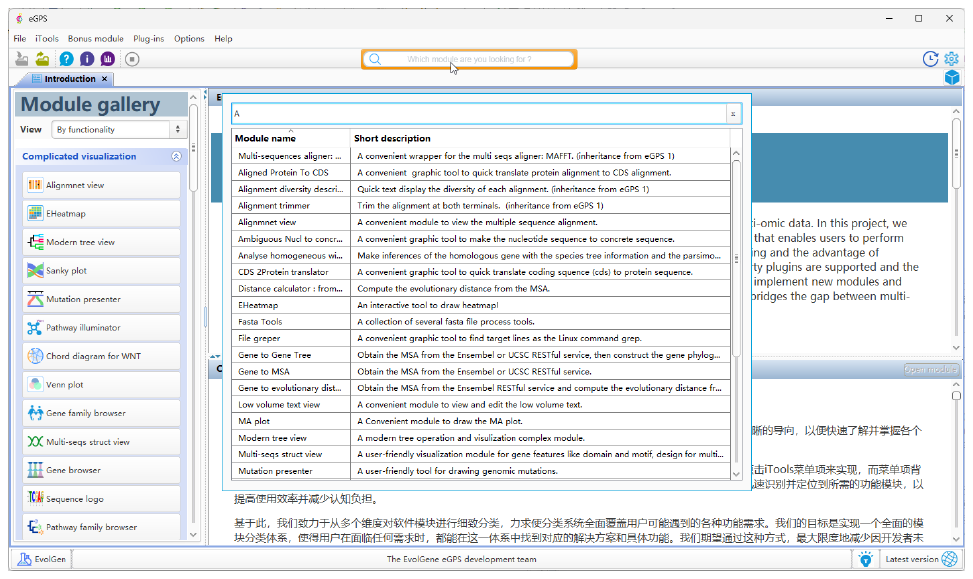

Fig. S3: The demonstration of the Module searcher functionality.

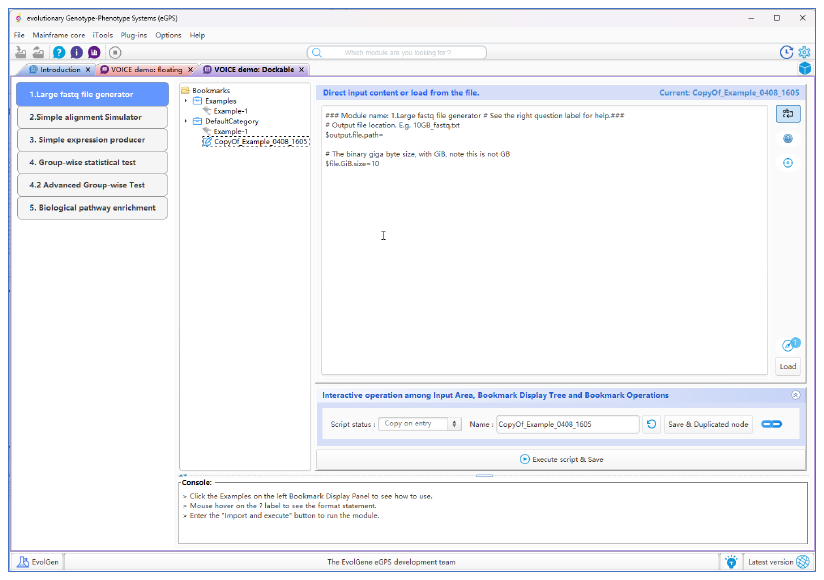

Fig. S4: The type 3 VOICE GUI (Fig. 4C) serves as a great operational platform to organize logic related pipelines

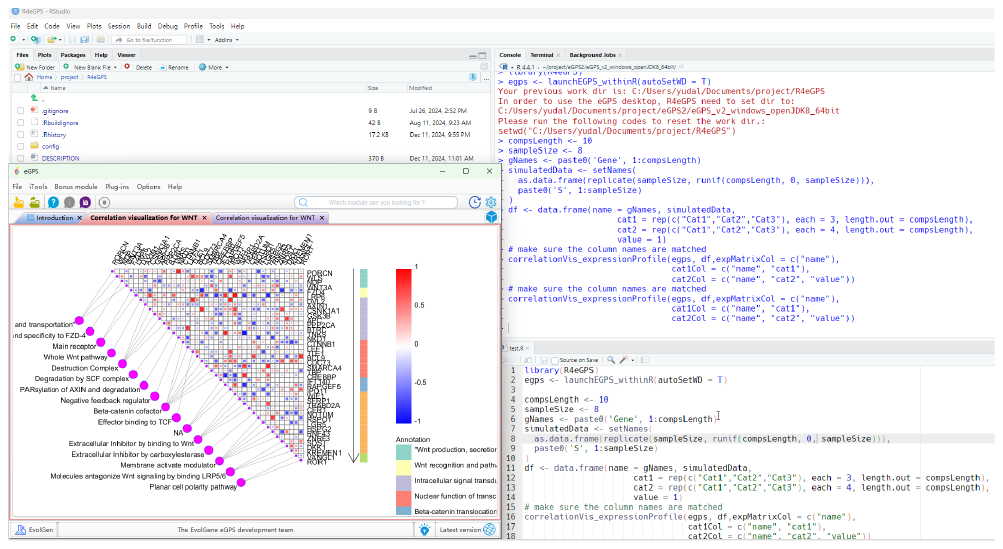

Fig. S5: The demonstration of the R to eGPS interaction with the R package R4eGPS.

A snapshot of the case study. The R/Posit GUI can be conveniently employed to invoke the eGPS 2.0, thus integrated the eGPS into the R ecosystem.

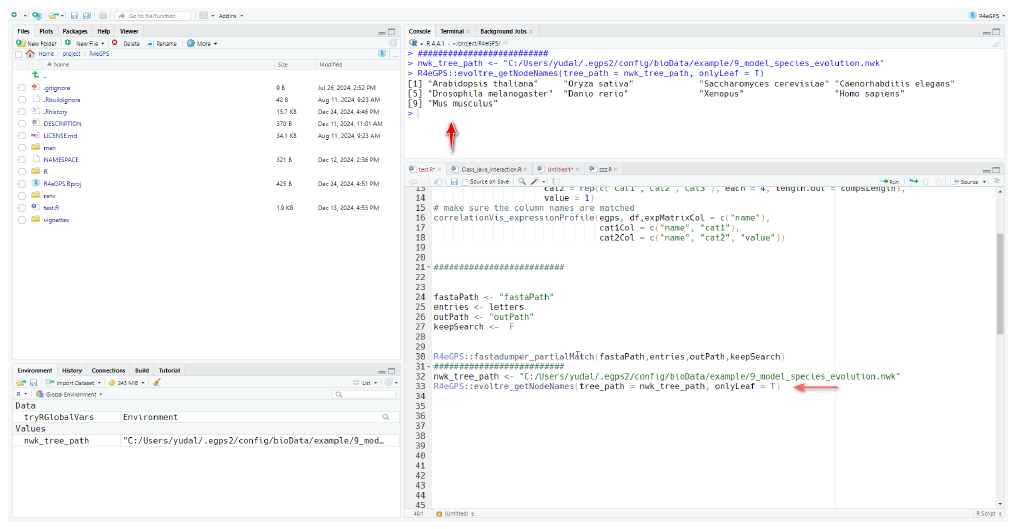

Fig. S6 R4eGPS package running demo: non-GUI functionality. The usage process is as common as the normal R packages, see package help or online user manual for details.

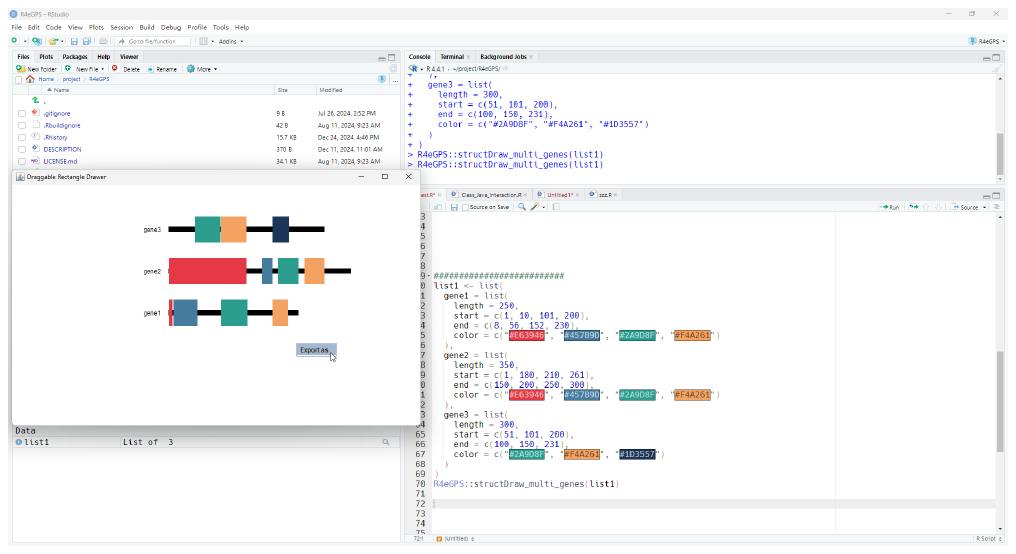

Fig. S7 R4eGPS package running demo: GUI functionality without the eGPS GUI mainframe. The usage process is as common as the normal R packages, see package help or online user manual for details.

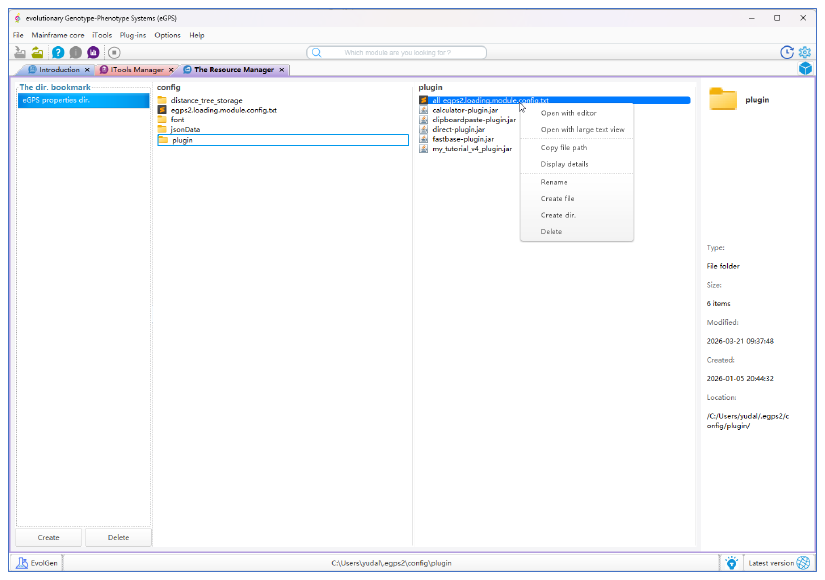

Fig. S8 The “File manager” module glance

Users can operate the file with right click, for example, “Open with editor” can turn to the “Text editor” module. See Fig. S10 for snapshot.

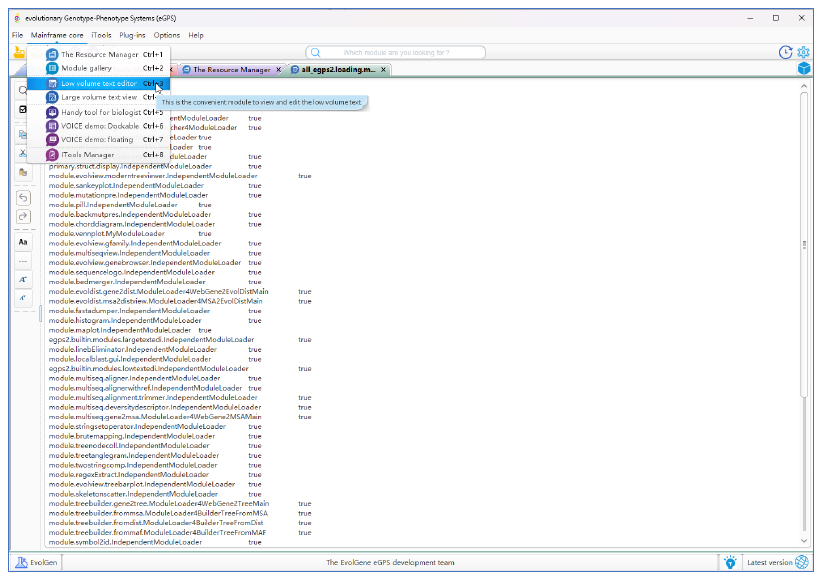

Fig. S9 The snapshot of two text editor: Low volume text view and Large volume text view

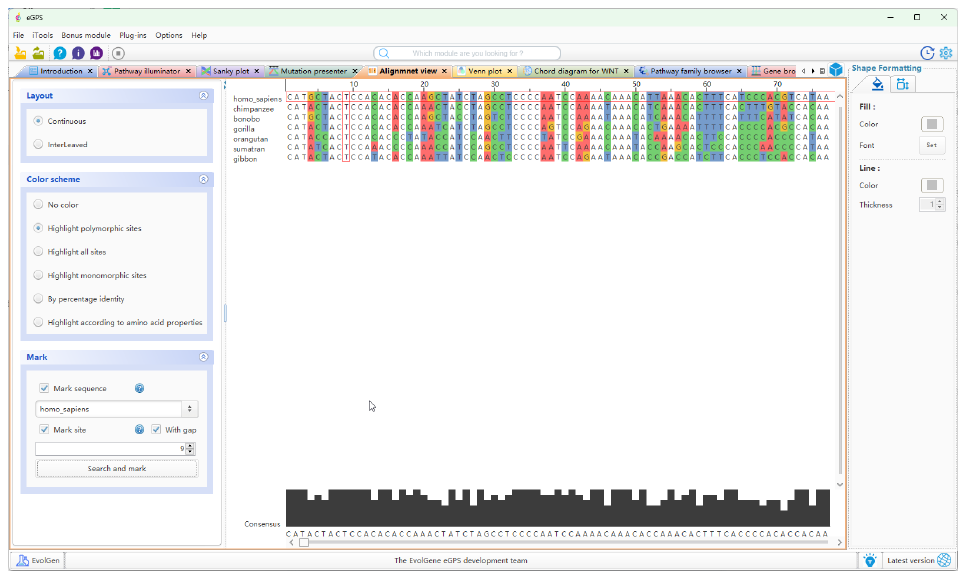

Fig. S10 The demonstration of the complex graphical module “Alignment view”.

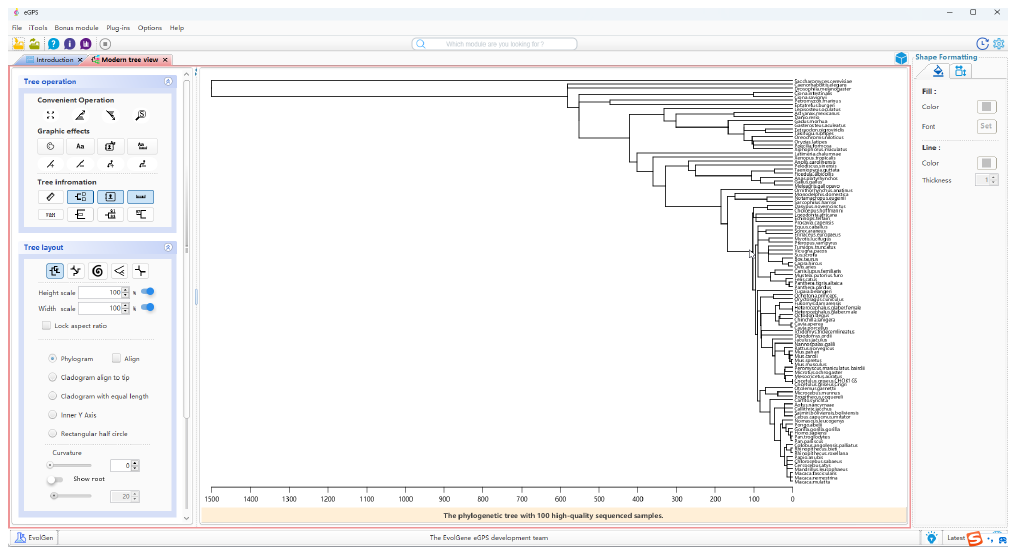

Fig. S11 The demonstration of the complex graphical module “Modern tree view”.

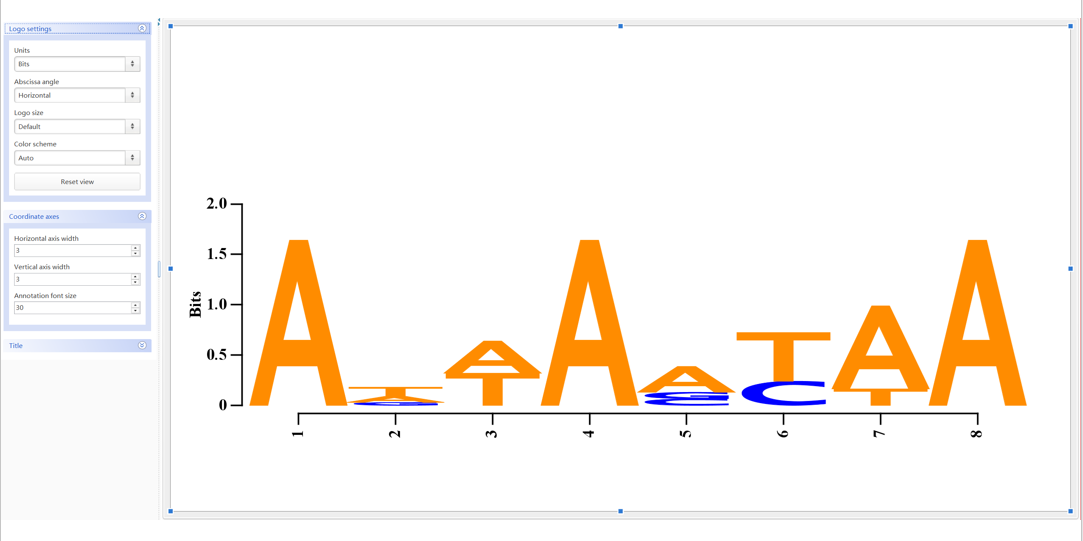

Fig. S12 Sequence logo of DNA alignment generated with the eGPS Sequence Logo module.
